# Ketone supplementation attenuates the decline in oxidative phosphorylation-related gene expression during exercise recovery in human skeletal muscle

**DOI:** 10.64898/2026.12.16.774565

**Authors:** Wout Lauriks, Myrthe Stalmans, Nathan Vermaerke, Siemon Vermeiren, Katrien Koppo, Chiel Poffé

## Abstract

**Introduction:** Post-exercise ketone supplementation has been shown to enhance endurance training adaptations. This includes altitude-like adaptations (increased EPO, increased capillarization) but also muscular adaptations such as increased mitochondrial content. Yet, the only genome-wide study of its acute effects on the human skeletal muscle transcriptome reports no differentially expressed genes. Because gene-level analyses may miss small, coordinated changes, we examined whether ketone supplementation after exercise induces pathway-level transcriptional responses and whether these responses are further modulated by hypoxia.

**Methods:** In a randomized, double-blind, placebo-controlled crossover design, fifteen recreationally active cyclists completed four sessions of 1h high-intensity interval cycling exercise. One hour post-exercise, participants received the ketone precursor (R)-1,3-butanediol (EK) or a placebo (CON) while residing in normoxia or normobaric hypoxia (∼3000m). Vastus lateralis biopsies were obtained 15 minutes (15MIN) and three hours (3H) post-exercise and were analyzed using transcriptome wide 3’ mRNA-sequencing, followed by targeted western blotting.

**Results:** Out of the 10,976 retained genes, 1937 genes were altered from 15MIN to 3H, whereas only four genes showed a Supplement x Timepoint interaction. In contrast, gene set enrichment analysis identified seven Hallmark pathways enriched for this interaction, with oxidative phosphorylation being the most strongly enriched (NES = 2.99). Oxidative phosphorylation gene expression decreased from 15MIN to 3H in CON but remained stable in EK. This pattern held across pre-specified Reactome pathways spanning pyruvate metabolism, citric acid cycle, electron transport, and ATP synthesis. Protein abundance of oxphos-complexes and PDHA1 phosphorylation were unaffected. Epithelial mesenchymal transition was the only pathway that showed an additional modulation by hypoxic exposure.

**Conclusion:** Post-exercise ketone supplementation induces a small, largely hypoxia-independent, coordinated transcriptional response, undetectable at the individual gene level, that might contribute to the mitochondrial adaptations observed with training followed by ketone supplementation.

## INTRODUCTION

Increasing blood ketone bodies through ketone supplementation, including ketone monoesters and ketone precursors, has gained considerable attention as a novel strategy to improve the adaptive response to exercise. Post-exercise ketone supplementation (PEKS) can lead to increased endurance performance (1,2), mitochondrial content (1), and mTORC1 signaling (3) as well as elevated blood EPO concentrations (4–7). These effects are, most likely, mediated by the ability of ketone bodies, primarily beta-hydroxybutyrate (βHB) and acetoacetate (AcAc), to act as signaling molecules (8).

Ketone-induced signaling effects have already been reported in skeletal muscle, with potential implications for exercise performance and training adaptations. Available evidence primarily points towards an impact on mitochondrial (1) and vascular signaling (7). For instance, a ketone ester-induced increase in serum EPO concentration following a three-week excessive training period was accompanied by a ∼40% increase in skeletal muscle capillarization, as well as elevated mRNA and protein expression levels of vascular endothelial growth factor (VEGF) and endothelial nitric oxide synthase (eNOS) (5). Importantly, these results could also have been mediated by the higher training load and energy intake observed in the ketone monoester group compared to the placebo group (2). In favor of a more direct effect, a second study employing an identical training load and dietary intake in both groups observed that a similar ketone monoester dosing strategy increased citrate synthase activity and mitochondrial complex II (succinate dehydrogenase) protein content in skeletal muscle after 7 weeks of endurance training (1). Most recently, acute PEKS has also been shown to enhance mRNA expression of VEGF, peroxisome proliferator-activated receptor γ coactivator 1-α (PGC-1α), and AMP-activated protein kinase (AMPK) both in normoxia and hypoxia (7).

Several mechanisms may underlie the ability of ketone bodies to modulate gene expression. First, ketone bodies can signal through G-protein coupled receptors to directly regulate gene transcription. AcAc has for instance been shown to stimulate G-protein-coupled receptor GPR43, which is capable of increasing nuclear localization of myocyte enhancer factor 2A (MEF2A) and PGC-1α after exercise (9). Additionally, ketone bodies can alter the epigenome both directly (through histone lysine β-hydroxybutyrylation) and indirectly (by inhibition of class I and class IIa histone deacetylases). Such effects have been associated with increases in specific mRNA levels, including genes associated with oxidative phosphorylation and mitochondrial respiration (10–12). Moreover, by increasing the NAD^+^/NADH ratio, ketone bodies may affect the activation of SIRT1 and SIRT3, both acting as deacetylases for histone and non-histone proteins in the nucleus and mitochondria (13–16).

Collectively, these mechanisms provide several plausible routes through which ketone bodies may alter skeletal muscle transcriptional responses to exercise, with earlier targeted approaches (qPCR, Western Blotting) revealing specific genes and proteins that may be affected by PEKS. However, the only study examining the acute impact of PEKS on the whole skeletal muscle transcriptome in humans reported no differentially expressed genes (17). This study performed untargeted RNA-sequencing on skeletal muscle biopsies obtained before and three hours following 90 min of moderate, steady-state cycling with concomitant ketone monoester or placebo ingestion. Importantly, the absence of significant individual gene responses does not necessarily mean the absence of a coordinated biological response. This is supported by earlier studies that have used gene set enrichment analysis (GSEA) to identify coordinated, relatively modest changes across functionally connected genes that may be overlooked when genes are considered individually (18–20). However, whether ketone supplementation induces such a coordinated response during post-exercise recovery remains to be determined. Building on our recent data showing that acute PEKS alters the expression of specific mRNAs (e.g., VEGF, PCG-1α, AMPK) both in normoxia and hypoxia (7), the present study aimed to investigate whether PEKS also induced coordinated skeletal muscle transcriptional responses during recovery both in normoxia and hypoxia.

## METHODS

### General study design

This study is part of a larger investigation, of which the primary findings and full experimental details have recently been published (7). Briefly, the study employed a randomized, double-blind, placebo-controlled, crossover design that involved four experimental sessions that were separated by a one-week washout period. Within each session (Figure 1), biopsies of the *m. vastus lateralis* (along with blood samples and physiological measurements) were performed (i) immediately after an identical 1h high-intensity interval training (HIIT) cycling bout and (ii) following a subsequent 3h recovery period. Throughout the recovery period, participants received either a ketone precursor supplement (Ketone-IQ®, exogenous ketosis, EK) or a taste and consistency-matched placebo supplement (CON) while remaining either under normoxic (N) or normobaric hypoxic (H, ∼3000m simulated altitude) conditions. This resulted in four experimental conditions per participant: i) N-EK ii) N-CON, iii) H-EK and iv) H-CON. The present study focuses on bulk RNA sequencing of the muscle biopsies obtained within this study.

**Figure 1:**
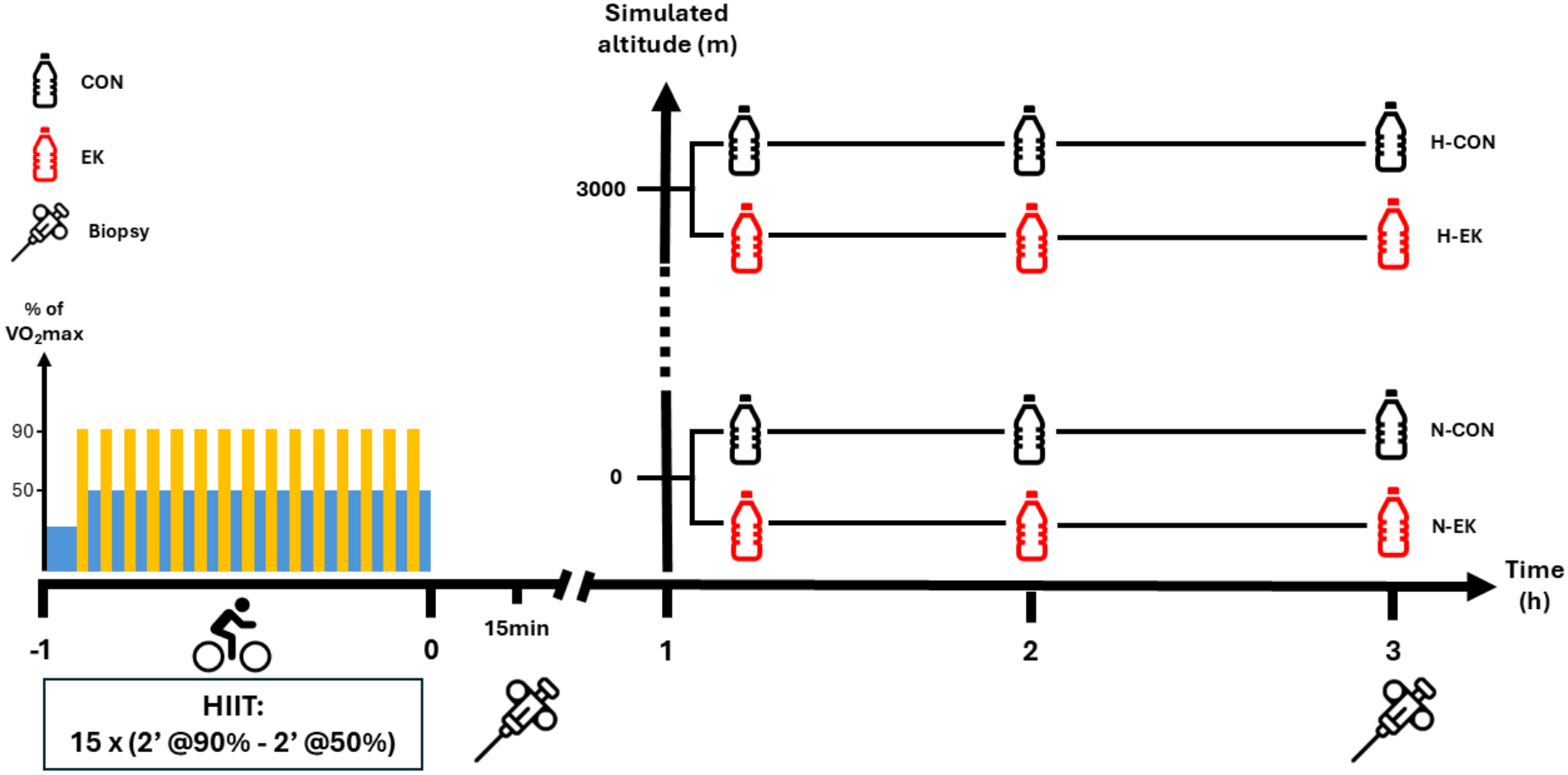
Schematic overview of the study protocol. Participants performed a high-intensity interval training (HIIT) after which a first muscle biopsy was obtained (15MIN). Thereafter, they recovered under one of the four experimental conditions: : i) N-EK ii) N-CON, iii) H-EK and iv) H-CON. Three hours after the training, a second biopsy was obtained (3H). All participants performed the protocol four times in total according a randomized, cross-over design.

### Participants and ethical approval

Fifteen (13 male, 2 female) recreationally active cyclists (*>*5 h cycling.week^−1^), participated in this study. All participants provided written informed consent prior to enrollment. This study was approved by the ethics committee of UZ/KU Leuven (B3222024001367) and conformed to the standards of the Declaration of Helsinki.

### Exercise protocol

The HIIT cycling bout was performed on a Cyclus-2 ergometer (Samcon BV, Sint-Niklaas, Belgium) and consisted of a 5-min warming-up at 50W, followed by 15 high-intensity intervals of 2 minutes at a power output corresponding to 90% of V̇O_2_max. Between intervals, participants had 2 minutes of active recovery at 50% of V̇O_2_max. The intensity of the intervals was reduced when participants were unable to sustain the required power output. Such adjustments were allowed only in the first session and were replicated in subsequent sessions.

### Supplementation protocol

During the post-exercise recovery period, participants received either Ketone-IQ® (EK), which contained 29% w/v of the ketone precursor R-1,3-butanediol (HVMN, Miami, FL, USA), or a taste and viscosity-matched, non-caloric placebo. The placebo consisted of 98.35% w/v water, 0.71% w/v Bitter Type Flavor, 0.04% w/v Monk Fruit Extract, 0.03% w/v Tasteva, 0.61% w/v citric acid, 0.02% w/v Natural Flavor Blend, 0.21% w/v Natural Bitter Masking Type Flavor, and 0.01% w/v Natural Passion Fruit Type Flavor, which are all (except water) identically present in EK. Participants received three dosages of 0.29 g R-1,3-butanediol.kgBW^-1^, which were provided 1, 2 and 3 hours after completion of HIIT, corresponding to a total dose of 0.87 g R-1,3-butanediol.kg^-1^ BW. This resulted in a blood βHB concentration of 1.17 ± 0.56 mM, 1.88 ± 0.62 mM and 2.32 ± 0.63 mM at 1.5h, 2.5h and 3.5h after training respectively (7). Conversely, blood βHB remained low (<0.8mM) in CON sessions. Furthermore, participants received a standardized dinner the night before each session as well as a standardized breakfast 1.5h before HIIT. Thirty minutes after finishing HIIT, participants received a high-carbohydrate (60g), high-protein (30g) recovery shake (6d Sports Nutrition, Antwerp, Belgium). A light lunch was provided 1.5h after HIIT.

### Altitude exposure protocol

One hour after HIIT, participants entered a controlled environmental room set to either sea level (normoxia (N)) or a simulated altitude of 3000 m (normobaric hypoxia (H); F_i_O_2_: 14.5%; P_i_O_2_: 110 mmHg). Throughout the recovery period, participants remained seated.

### Muscle biopsy procedure

*M. vastus lateralis* biopsies were collected 15 minutes post-HIIT (15MIN) and three hours post-exercise (3H; two hours into the session-specific recovery protocol). Under local anesthesia (2% xylocaine without adrenaline, 1mL subcutaneous), a 5-mm Bergström-type needle was used to obtain ∼100-200 mg of bulk muscle tissue. The biopsy was cleaned of visible blood, snap-frozen in liquid nitrogen and stored at -80°C until further analysis. Within each session, both biopsies were obtained from the same leg through the same incision, with the needle first directed distally (15MIN) and then proximally (3H). The biopsied leg was alternated between sessions. One biopsy was not collected at the participant’s request, resulting in a total of 119 biopsies (2 biopsies per session x 4 sessions per participant x 15 participants, one missing 3H sample in H-CON).

### RNA sequencing

Total RNA was extracted from 10.0 ± 0.3 mg (range: 9.5-10.5 mg) of macro-dissected, snap-frozen muscle tissue within 6 months of collection. Following addition of TRIzol (Thermo Fisher Scientific, Vilvoorde, Belgium; 150 µL per 10 mg tissue), tissue was homogenized on a FastPrep-24 instrument together with 8 silicon carbide beads (MP Biomedicals, Santa Ana, CA, USA; 5 x 30 seconds at 6 m.s^-1^, 2 minutes cooling on ice between cycles), followed by a 5 min incubation at room temperature to allow complete dissociation of nucleoprotein complexes. Chloroform (30µL) was added, samples were vortexed and incubated for 3 minutes at room temperature, then centrifuged (15 minutes, 12,000 x g, 4°C). The aqueous (RNA-containing) phase was transferred to a new tube and RNA was precipitated by adding isopropanol (75µL), brief vortexing, and incubating for 10 minutes at 4°C, followed by centrifugation (10 minutes, 12,000 x g, 4°C). The resulting RNA pellet was washed three times with 75% ethanol (150µL per wash), with centrifugation (5 minutes, 7,500 x g, 4°C) after each wash and complete air-drying after the final wash. The pellet was resuspended in 9µL of RNase-free water.

RNA quality and quantity were assessed using a SimpliNano spectrophotometer (GE Healthcare, Chicago, IL, USA), yielding a concentration of 532 ± 141 ng.mg^-1^ frozen muscle tissue (ww) and an A260/A280 ratio of 1.91 ± 0.03. Isolated RNA was stored at -80°C until further processing.

Sequencing of the RNA was performed by Genomics Core Leuven (UZ Leuven, Leuven, Belgium). First, RNA integrity number (RIN) quality control was performed on a subset of 48 samples and revealed an average RIN of 9.23 ± 0.43 (2 samples were excluded from further analysis due to a RIN<3). Sequencing libraries were prepared using the Lexogen Quantseq 3’ mRNA-seq Library Prep Kit and sequenced single-end on the Illumina NextSeq 2000 system, yielding an average of 7.23 ± 2.23 million raw reads per sample. Raw sequencing reads were quality-controlled with FastQC (v0.11.7) and adapter-trimmed with Trimmomatic (v0.39) (21). Trimmed reads were aligned to the human reference genome (hg38, Ensembl release 113 annotation) using HISAT2 (v2.2.1) (22), achieving an average alignment rate of 61.4 ± 4.0%. Alignment rates were consistent across samples and experimental groups. The proportion of unaligned reads is consistent with residual ribosomal RNA content, likely reflecting incomplete poly(A) selection combined with poor reference-genome resolution of rRNA loci. Gene-level read counts were generated using featureCounts (Subread package: v2.1.1) (23). Given that two additional samples failed during library preparation, a total of 115 samples across 15 participants were included in the final RNA-seq analysis (n=28 for N-EK, n=29 for N-CON, n=29 for H-EK and n=29 for H-CON).

### Differential gene expression

Differential gene expression analysis was performed using DESeq2 (1.50.2) in R (v4.5.1) (24). Genes with low counts were filtered prior to analysis, retaining only genes with a count ≥10 in at least 15 samples. A full factorial design was specified, including ‘Participant’ as a covariate to account for the repeated-measures structure, along with main effects of ‘Oxygen’ (H *vs.* N), ‘Supplement’ (EK *vs.* CON) and ‘Timepoint’ (3H *vs.* 15MIN), and all two- and three-way interactions between these factors. As the model uses reference-level coding, main effects and two-way interactions were extracted as numeric contrasts representing the average effect across all levels of the remaining factor(s). Variance-stabilizing transformation was applied for principal component analysis to visualize overall sample clustering. For each main effect and interaction term, genes were considered differentially expressed at an adjusted p-value (padj) (Benjamini-Hochberg false discovery rate) of < 0.05. No cutoff was applied for fold change (Log_2_FC).

### Gene set enrichment analysis

Gene Set Enrichment Analysis (GSEA) was performed on all main and interaction effects using the fgsea R package (version 1.36.2) (19,25). All detected genes were ranked according to the DESeq2 Wald statistic, with positive and negative values indicating the direction and magnitude of differential expression. Hallmark gene sets (collection H) were obtained from the Molecular Signatures Database (MSigDB) using the msigdbr R package (version 26.1.0) (26). Pre-ranked GSEA was performed using the multilevel implementation of fgsea. For each pathway, the normalized enrichment score (NES) and Benjamini-Hochberg adjusted p-value are presented. Pathways were considered significantly enriched at padj < 0.05.

A follow-up analysis to the Hallmark Oxidative Phosphorylation pathway in the GSEA of the Supplement x Timepoint interaction effect was performed. First, a subset of REACTOME pathways was selected for further, more specific, investigation. Reactome Pyruvate Metabolism (R-HSA-70268), Reactome Citric Acid Cycle TCA Cycle (R-HSA-71403), Reactome Respiratory Electron Transport (R-HSA-611105), Reactome Formation of ATP by Chemiosmotic Coupling (R-HSA-163210), and Reactome Mitochondrial Uncoupling (R-HSA-166187) were selected prior to conducting the analysis as to include all steps of the oxidative energy production cascade. An identical GSEA pipeline was used as described above. Reactome gene sets were obtained from MSigDB (collection [C2:CP:REACTOME], msigdbr version 26.1.0). Multiple testing correction (Benjamini-Hochberg) was applied for this subset instead of the whole REACTOME pathway collection. Reactome Mitochondrial Uncoupling was not included in the final analysis as it only contained four detected genes while GSEA cutoff was set at 15. To assess the extent to which enrichment of the targeted REACTOME pathways reflects distinct transcriptional signals rather than being driven by a cluster of shared leading-edge genes, pairwise gene overlap between these pathways was quantified. Overlap was calculated at the leading-edge gene level for each pathway using the Jaccard index (*Jaccard* = 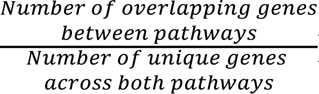) (27).

### Leading-edge gene z-score visualization

To visualize the effect of EK over the recovery period for the identified enriched pathways, a leading-edge gene analysis was performed for the Supplement x Timepoint and Three-way interaction effect, as these interaction effects directly addressed the research question. For each pathway, leading-edge genes were extracted from the fgsea output and variance-stabilized expression values (DESeq2 vst function) for these genes were standardized (z-scored) across samples. A composite z-score was calculated *per* sample as the mean z-scored expression across all leading-edge genes for a specific pathway. Data handling and summary statistics (mean ± standard error per condition and timepoint) were performed using the tidyverse R package (version 2.0.0). Additionally, using the same z-scores, a heatmap was constructed to show all leading-edge genes for each pathway. To reduce redundancy, shared genes were assigned to one pathway following the oxidative energy production cascade: Reactome Pyruvate Metabolism > Reactome Citric Acid Cycle TCA Cycle > Reactome Electron Transport Chain > Reactome Formation of ATP by Chemiosmotic Coupling > Hallmark Oxidative Phosphorylation. Data are presented as the difference between 3H and 15MIN for EK and CON.

### Western blot analyses

As a follow-up to the observed transcriptomic effects, the expression of representative protein were quantified. Snap-frozen muscle tissue (16-18 mg) was homogenized 5 x 20s at 4.0 m.s^-1^ in ice cold lysis buffer (1:10, w/v; 50mM Tris-HCl, pH 7.0, 270 mM sucrose, 5mM EGTA, 1mM EDTA, 1mM sodium orthovanadate, 50mM glycerophosphate, 5mM sodium pyrophosphate, 50mM sodium fluoride, 1mM dithiothreitol, 0.1% Triton X-100 and a complete protease inhibitor tablet (Roche Applied Science, Vilvoorde, Belgium)). Homogenates were centrifuged at 10,000 x g for 25 minutes after which supernatant was collected and stored at -80°C. Protein concentration was measured using the DC protein assay kit (Bio-Rad laboratories, Nazareth, Belgium). Lysates (25µg of total protein) were loaded and separated by Novex Tris-Glycine Plus Midi protein gels (4-12%, 1.0 mm; WXP41220BOX; Thermo Fisher Scientific, Waltham, MA, USA). All eight samples of a given participant were loaded onto the same membrane, such that all within-participant comparisons were made within a single gel. After transfer to a polyvinylidene difluoride membrane (0.45µm), membranes were labeled with No-Stain Protein Labeling Reagent (A44449, Thermo Fisher Scientific, Waltham, MA, USA) according to the manufacturer’s instructions. Membranes were then blocked in Tris-buffered saline with Tween-20 (TBS-T), containing 5% bovine serum albumin (BSA) for 1h. Membranes were incubated overnight at 4°C in TBS-T containing 5% BSA with the following antibodies: Anti-PDHA1 antibody (9H9AF5, Abcam, Cambridge, UK), Phospho-Pyruvate Dehydrogenase alpha1 (Ser293) antibody (#31866, Cell Signaling Technology, Danvers, MA, USA), co-incubated on the same membrane; and Total OXPHOS WB antibody cocktail (ab110413, Abcam, Cambridge, UK) on a separate membrane. After removal of the primary antibody, membranes were incubated for 45 minutes with the corresponding fluorescent secondary antibody, being goat anti-mouse IgG (H+L) Alexa Fluor Plus 680 (A32729, Thermo Fisher Scientific, Waltham, MA, USA; 0.1 µg.mL^-1^) and goat anti-rabbit IgG (H+L) Alexa Fluor Plus 800 (A32735, Thermo Fisher Scientific, Waltham, MA, USA; 0.1 µg.mL^-1^), allowing total and phosphorylated PDHA1 to be detected simultaneously in separate channels on the same membrane. Membranes were imaged on an iBright FL1500 imaging system (Thermo Fisher Scientific, Waltham, MA, USA). Band signals were quantified as local background-corrected volumes and normalized to the total protein signal of the corresponding lane, using iBright Analysis Software (Cloud-based version, accessed November 2026, Thermo Fisher Scientific, Waltham, MA, USA).

Further statistical analyses were performed in GraphPad Prism (version 10.3.1, GraphPad Software, Boston, MA, USA). Owing to an artefact affecting one corner of a single membrane, four values (within 1 participant) of complex I could not be quantified and were excluded. All remaining values were log2-transformed, so that increases and decreases of equal magnitude contributed symmetrically and group means were not biased by the asymmetry inherent to ratios. 15MIN values were subtracted from 3H to obtain within-session log2 differences. Outliers were subsequently identified per condition within each outcome using the ROUT method (Q = 1%), which flagged four values that were removed prior to further analysis).

Difference scores were analyzed using a mixed-effects model (REML) with Supplement and Oxygen as within-participant factors and Participant as a random effect. All available values were included, such that all 15 participants contributed to each outcome. Since the analysis was performed on difference scores (*i.e.,* 3H-15MIN), the main effects of Supplement and Oxygen correspond to the Supplement x Time and Oxygen x Time interactions of the full factorial model. Similarly, the Supplement x Oxygen effect represents the full three-way interaction effect. Data are presented as log2 differences in the figures, whereas percentage changes reported in the text represent back-transformed geometric means.

## RESULTS

### Differential gene expression analysis

Principal component analysis (PCA) of normalized gene expression data demonstrated a clear separation between the samples collected at 15MIN and 3H along PC2 (Figure 2). Conversely, no clear clustering was observed based on supplement or oxygen condition.

**Figure 2:**
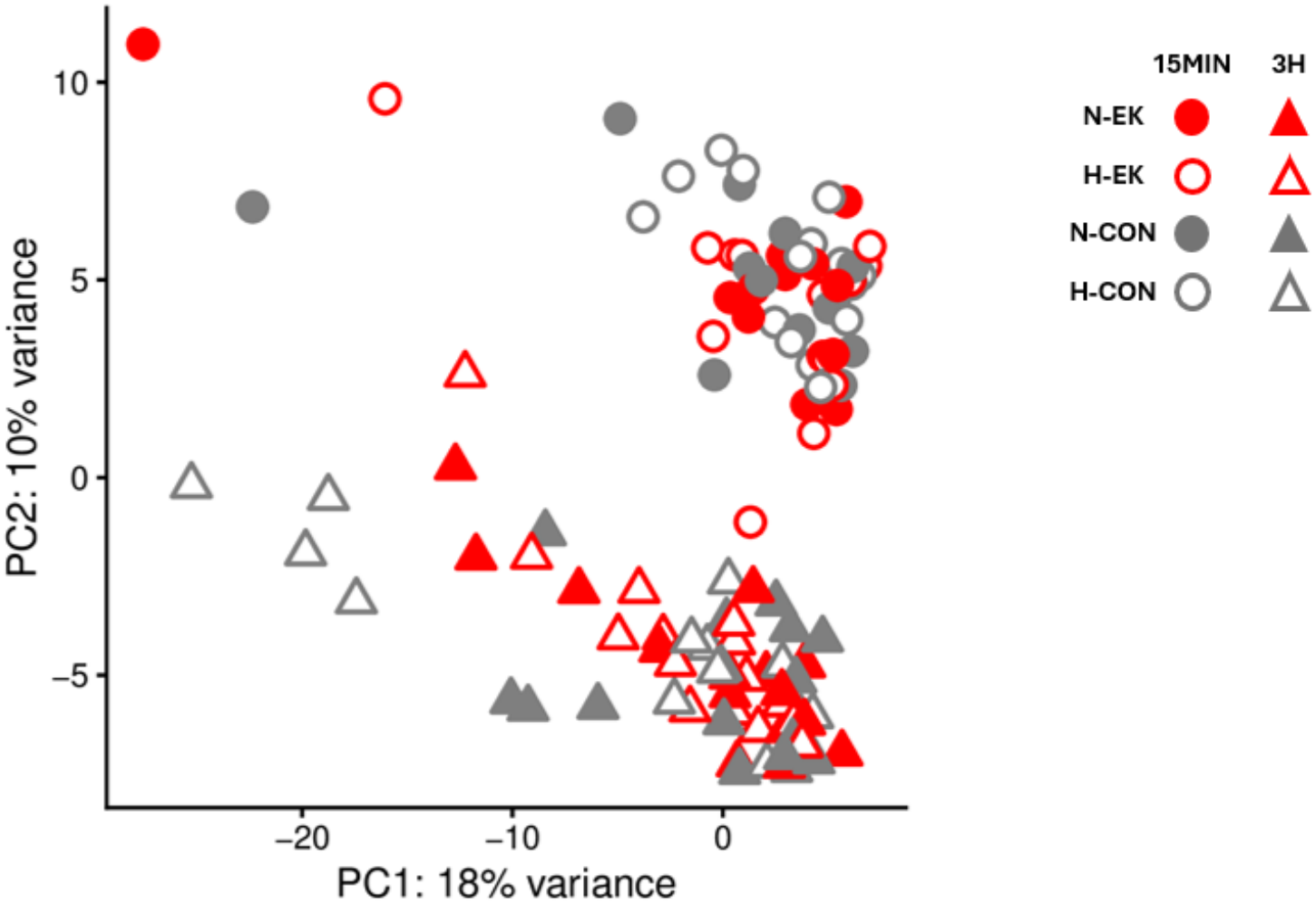
Principal component analysis plot. PC1 and PC2 explain 18% and 10% of variance respectively. Samples cluster according to timepoint but not to supplement or oxygen.

The main effect of Timepoint (3H *vs.* 15MIN) revealed 1937 differentially expressed genes (DEGs; padj<0.05; Figure 3A), of which 1072 were upregulated and 865 were downregulated (Top 5 genes: KLF2, CCN1, ID1, NEDD9, DUSP1; Full list in Table S1). The main effect of Oxygen (Hypoxia *vs.* Normoxia) showed 18 DEGs (11 up- and 7 downregulated; Figure 3B; Top 5 genes: TCEAL3, MYBPH, MTSS2, ARPC2, ACTC1; Full list in Table S1), while the main effect of Supplement (EK *vs.* CON) showed no DEGs (Figure 3C). The Supplement x Timepoint interaction effect showed 4 DEGs (3 upregulated (XK, HAX1, KLHDC3) and 1 downregulated (EIF3C); Figure 3D; Full list in Table S1), while no DEGs were found for the Oxygen x Supplement (Figure 3E), Oxygen x Timepoint (Figure 3F) or the three-way interaction effect (Figure 3G).

**Figure 3:**
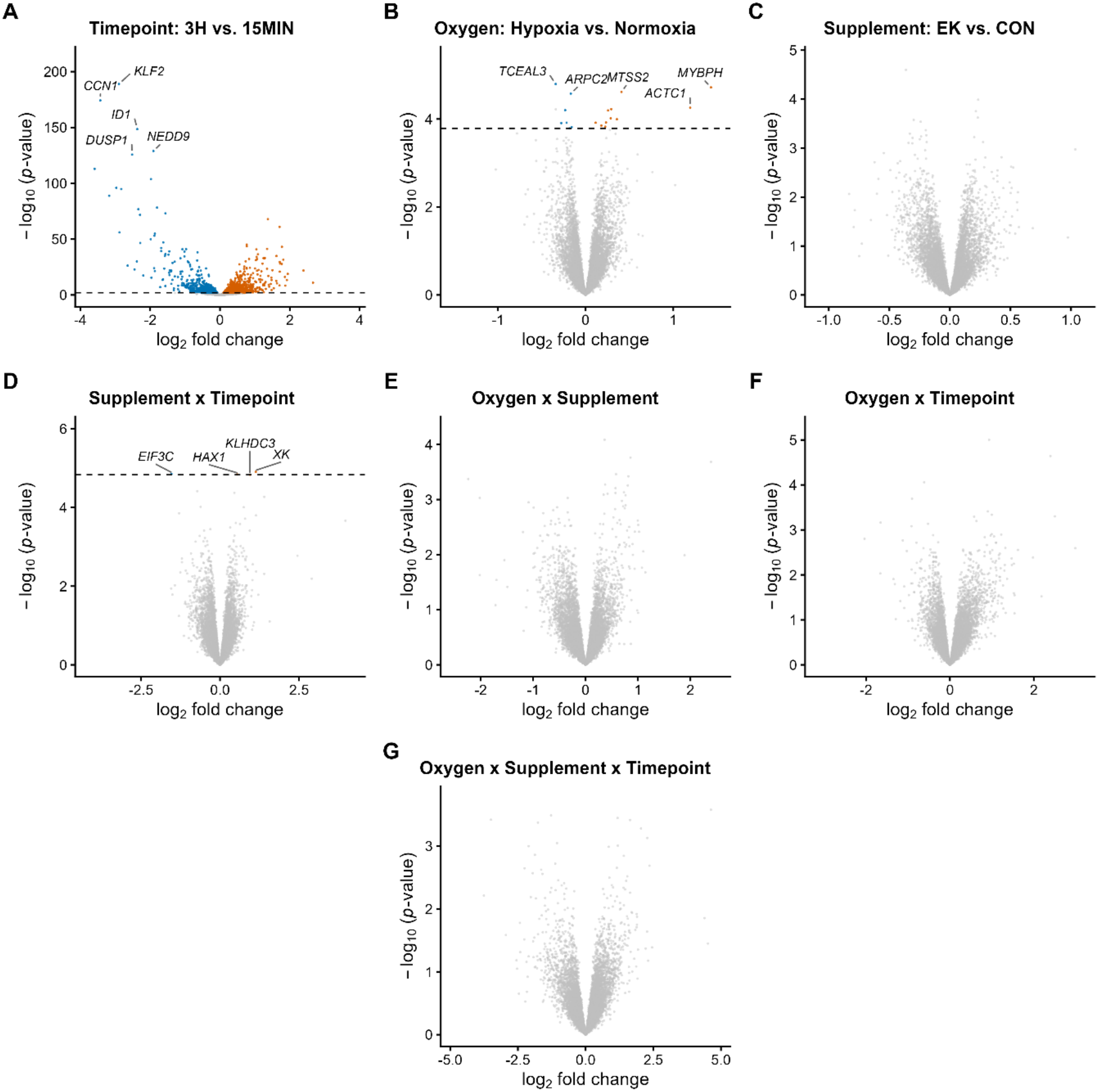
Volcano plots showing differential expression of genes in the (A) main effect of Timepoint (3H vs. 15MIN), (B) main effect of Oxygen (Hypoxia vs. Normoxia), (C) main effect of Supplement (EK vs. CON), (D) Supplement x Timepoint interaction, (E) Oxygen x Supplement interaction, (F) Oxygen x Timepoint interaction and (G) Oxygen x Supplement x Timepoint interaction. Main and interaction effects were estimated as averages over the levels of the other factors. The negative logarithm of the raw p value is used for visualization, while the Benjamini-Hochberg adjusted p value is used as a cutoff (padj<0.05, dashed line, shown only for effects with significant genes). Orange and blue dots indicate significantly up- and downregulated genes, respectively; grey dots indicate non-significant genes. For main effects, up- and downregulation refer to respectively higher and lower expression in the first named condition. For interaction effects, they indicate a more positive or more negative effect of EK or Hypoxia across the levels of the second factor.

### Hallmark GSEA

GSEA using the Hallmark collection identified 13 enriched pathways for the main effect of Timepoint (3H *vs.* 15MIN; padj < 0.05; Figure 4, full list in Table S1). Eleven pathways showed a decrease over time (normalized enrichment score (NES) < 0), with Hallmark oxidative phosphorylation (NES = -2.57, padj < 0.001), TNFα signaling via NF-κβ (NES = -2.47,padj < 0.001), and TGFβ signaling (NES = -2.27, padj < 0.001) showing strong (NES ≥ 2) negative enrichments. Two pathways showed moderate increases over time: Hallmark IL6 JAK STAT3 signaling (NES=1.88, padj=0.003) and MYC targets V2 (NES=1.85, padj=0.011).

**Figure 4:**
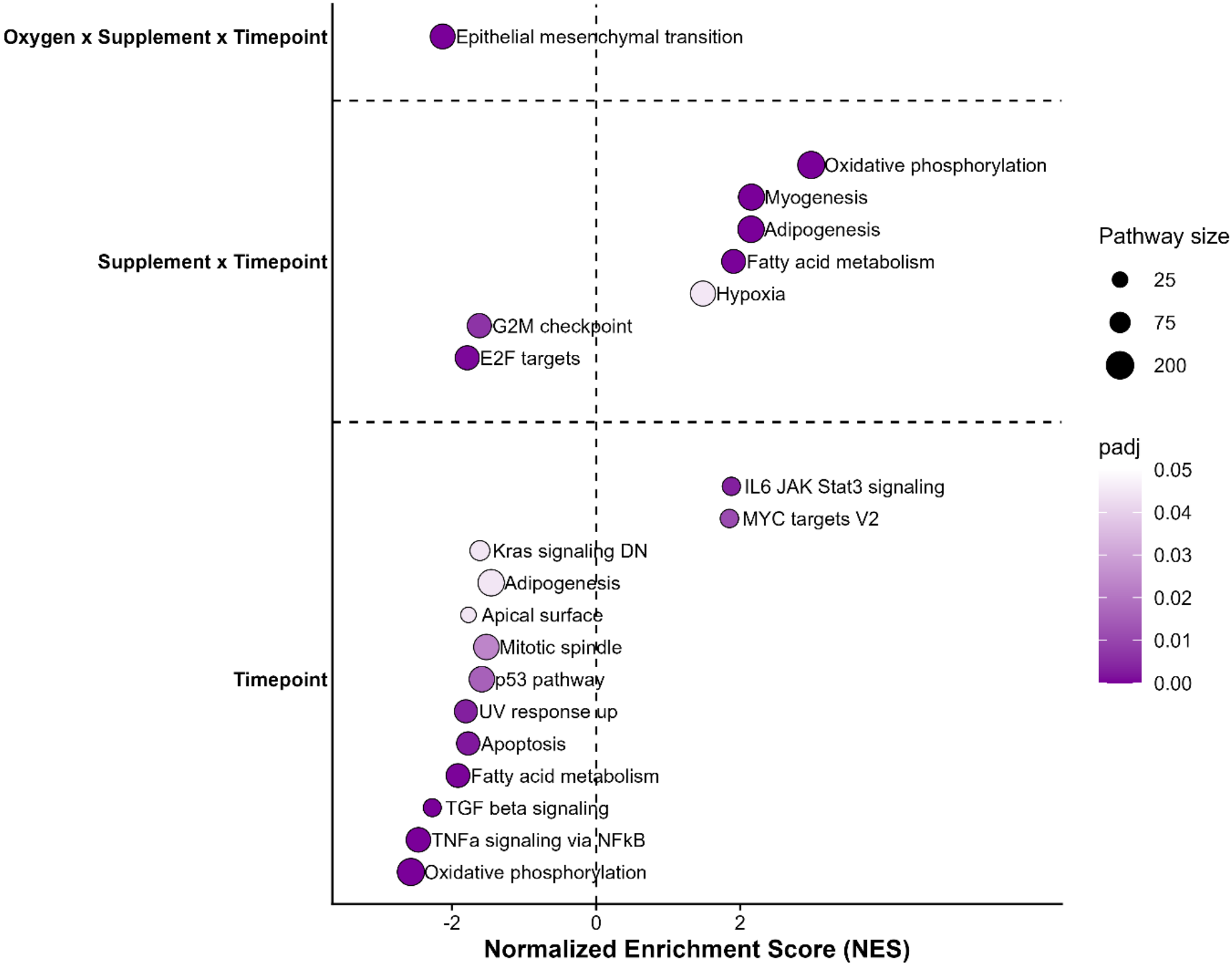
Normalized enrichment score (NES) bubble plot showing the significantly enriched Hallmark pathways for the main effect of timepoint, the supplement x timepoint interaction effect and the oxygen x supplement x timepoint interaction effect. Bubble size indicates the number of detected genes included in the pathway, while color indicates the significance of the enrichment. A positive NES score in the main effect of time indicates upregulation over time, while a positive NES score in the Supplement x Timepoint interaction indicates a positive effect over time with EK. A positive NES score for the Three-way interaction indicates a positive effect with hypoxia on top of the effect of EK over time.

For the Supplement x Timepoint interaction effect, a total of 7 pathways showed significant enrichment (Figure 4, full list in Table S1). Five pathways exhibited moderate to strong positive responses over time with EK compared to CON (Hallmark oxidative phosphorylation (NES = 2.99, padj < 0.001, Figure 5A), myogenesis (NES = 2.16, padj < 0.001) and adipogenesis (NES = 2.15, padj = 0.001), fatty acid metabolism (NES=1.91, padj<0.001) and hypoxia (NES=1.48, padj=0.045)). Two pathways showed a more negative temporal response with EK (Hallmark E2F targets (NES = -1.79, padj = 0.049) and G2M checkpoint (NES=-1.62, padj=0.006)).

**Figure 5:**
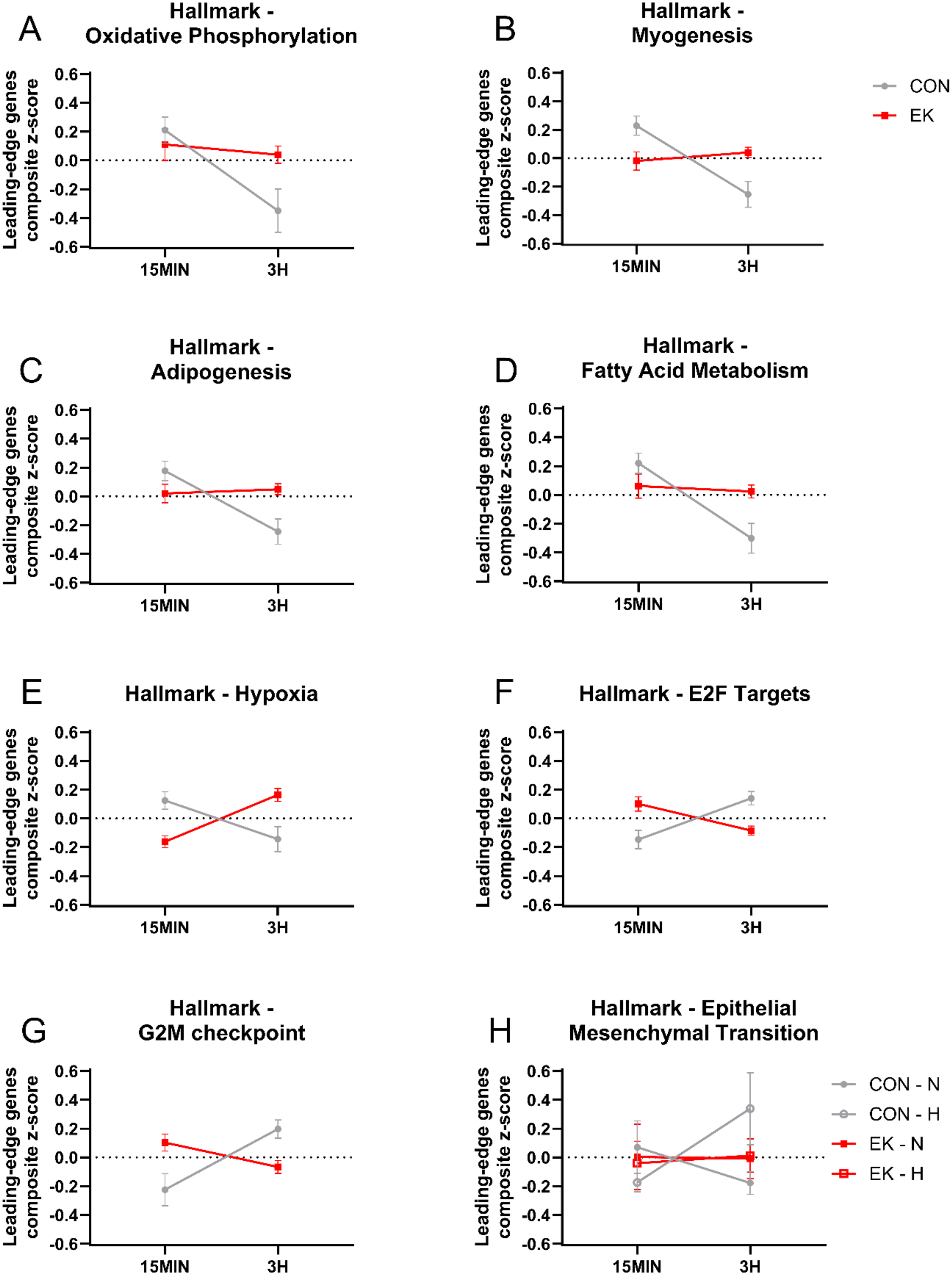
Leading-edge genes composite z-scores of Hallmark (A) Oxidative phosphorylation, (B) Myogenesis, (C) Adipogenesis, (D) Fatty acid metabolism, (E) Hypoxia, (F) E2F targets and (G) G2M checkpoint in the Supplement x Timepoint interaction effect, and (H) Epithelial mesenchymal transition in the three-way interaction effect. Composite z-scores represent the mean z-standardized expression of all leading-edge genes per sample. Data are presented as mean ± SEM. Because these scores are based only on the leading-edge genes, these trajectories are shown for illustrative purposes and do not constitute independent statistical evidence.

The Three-way interaction effect (Oxygen x Supplement x Timepoint) identified Hallmark epithelial mesenchymal transition (NES = -2.13; padj < 0.001, Figure 4, full list in Table S1) as the only, yet strong, significantly enriched pathway.

GSEA results for the remaining effects (main effect of Supplement: 6 pathways, main effect of Oxygen: 6 pathways, Oxygen x Supplement interaction: 6 pathways, Oxygen x Timepoint interaction effect: 12 pathways) are provided in the supplementary material (Table S1).

To characterize the temporal expression patterns underlying the enrichments detected for our primary contrasts of interest (Supplement x Timepoint and Three-way interaction effect), leading-edge gene composite Z-scores were calculated. For the enriched pathways in the Supplement x Timepoint interaction (Figure 5A-G), all five positively enriched pathways (Hallmark oxidative phosphorylation, myogenesis and adipogenesis, fatty acid metabolism and hypoxia), showed z-scores decreasing over time in CON, while staying stable (oxidative phosphorylation, myogenesis, adipogenesis, fatty acid metabolism) or increasing (hypoxia) in EK. In contrast, composite Z-scores for Hallmark E2F Targets and G2M checkpoint increased over time in CON, but decreased in EK. For Hallmark Epithelial mesenchymal transition (Three-way interaction effect), the composite score remained stable for both EK groups from 15MIN to 3H. Conversely, in CON, HYP increased Z-scores over time, whereas NORM decreased them (Figure 5H).

### REACTOME GSEA

Given that Hallmark oxidative phosphorylation was the most strongly enriched pathway among the Supplement x Timepoint effect, we performed a hypothesis-driven follow-up by evaluating pre-specified underlying Reactome pathways spanning the oxidative metabolism cascade (*i.e.,* pyruvate metabolism, citric acid cycle, respiratory electron transport, formation of ATP by chemiosmotic coupling and mitochondrial uncoupling; the latter one was excluded given only 4 detected genes were included in that pathway). All four remaining pathways were significantly enriched, with moderate to strong (+1.49 to +2.26) positive NES (Figure 6A). Each of these pathways demonstrated a similar temporal pattern as observed for Hallmark oxidative phosphorylation, with composite Z-scores remaining stable in EK but decreasing from 15MIN to 3H in CON (Figure 6B-E).

**Figure 6:**
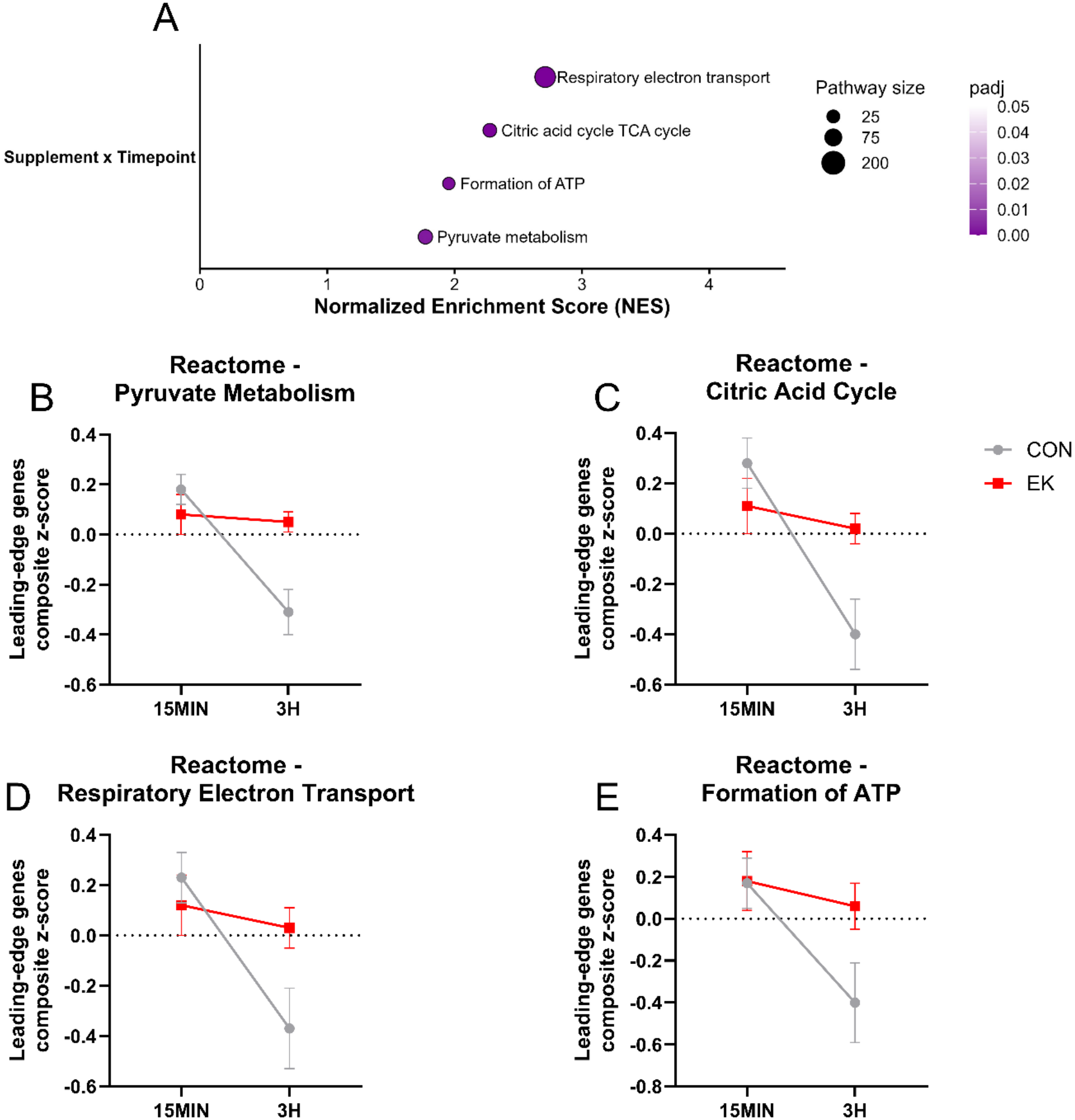
(A) Normalized enrichment score (NES) bubble plot showing the significantly enriched pre-specified Reactome pathways related to the Hallmark Oxidative phosphorylation pathway identified in the Supplement x Timepoint interaction effect. Bubble size indicates the number of detected genes in the pathway, while color indicates the significance of the enrichment (padj). Leading-edge gene composite z-scores over time in EK and CON for (B) Pyruvate metabolism, (C) Citric acid cycle, (D) Respiratory electron transport and (E) Formation of ATP. Composite z-scores represent the mean z-standardized expression of all leading-edge genes per sample; data are presented as mean ± SEM. Because these scores are based only on the leading-edge genes, these trajectories are shown for illustrative purposes and do not constitute independent statistical evidence.

No overlap was found for five of the six pairs (Jaccard = 0.00). Only the citric acid cycle and respiratory electron transport pair shared 7 leading-edge genes (7/79 leading-edge genes, Jaccard = 0.08), mainly consistent with the metabolic junction expected between these two processes (*i.e.,* succinate dehydrogenase).

## COMBINED LEADING-EDGE EXPRESSION SIGNATURE

Leading-edge genes from the Hallmark oxidative phosphorylation and the four enriched Reactome pathways were combined into heatmaps to visualize the recovery pattern across the full cascade (Figure 7). In agreement with the leading-edge composite Z-scores, most genes showed a decrease from 15MIN to 3H in CON, whereas they remained stable in EK.

**Figure 7:**
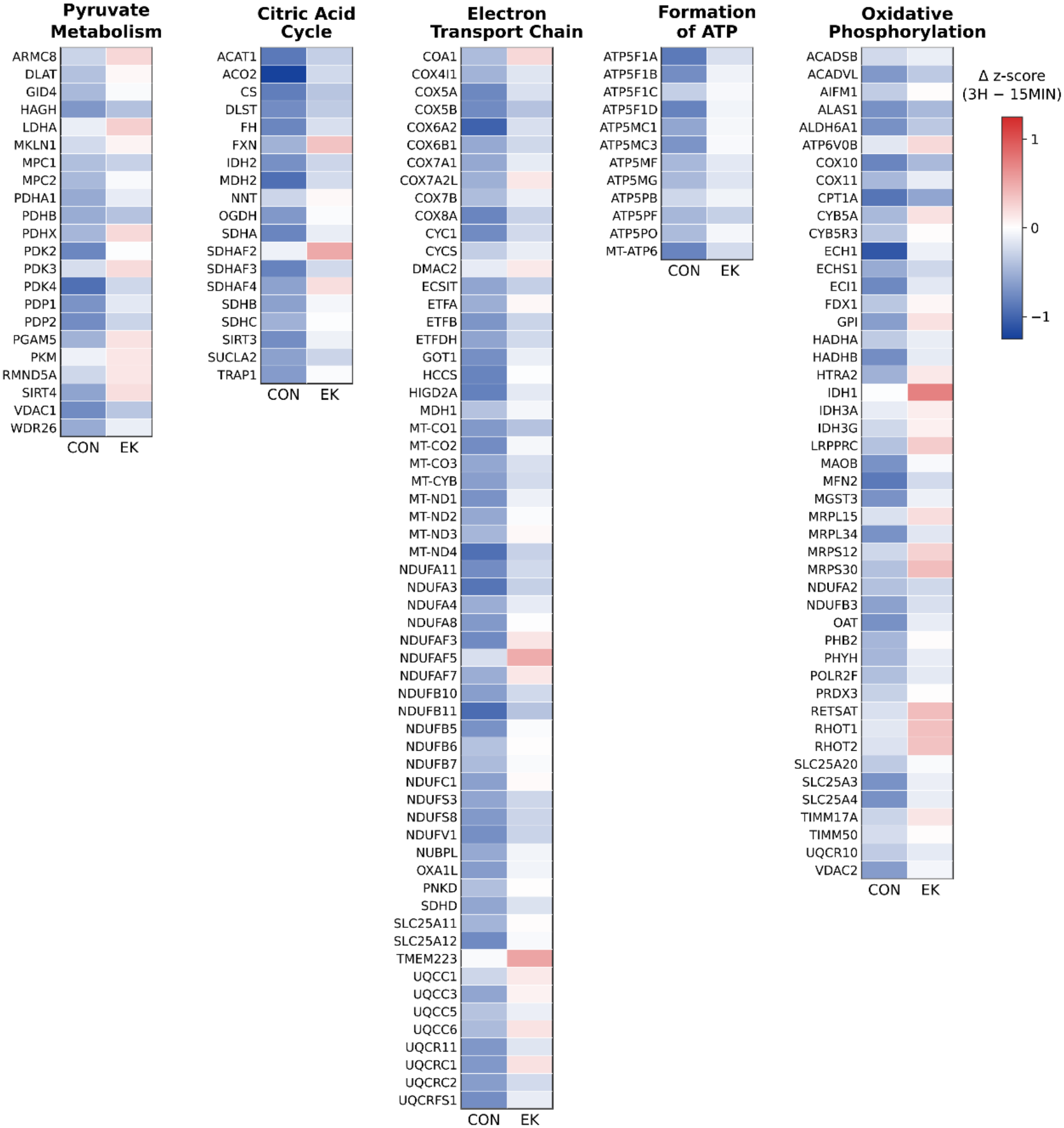
Heatmaps of the leading-edge genes delta z-score (3H vs. 15MIN) from the four Reactome pathways (Pyruvate metabolism, Citric acid cycle, Electron transport chain and Formation of ATP) and Hallmark Oxidative phosphorylation. Leading-edge genes represented in more than one pathway were assigned to a single pathway based on the following priority order: Pyruvate metabolism > Citric acid cycle > Electron transport chain > Formation of ATP > Oxidative Phosphorylation.

## PROTEIN CONTENT OF MITOCHONDRIAL MARKERS

To identify whether the observed divergence in transcript abundance translated into protein differences, we subsequently determined protein abundance of oxidative phosphorylation complexes I, II, III and V, and the ratio of phosphorylated to total PDHA1 in muscle samples obtained at 15MIN and 3H (Figure 8). These markers were selected because they correspond directly to the pathways enriched in the Supplement x Timepoint interaction. None of these targets showed a Supplement x Timepoint, Oxygen x Timepoint or Three-way interaction effect (Table S2, all p>0.05). The Supplement x Timepoint estimates were modest and their confidence intervals always included zero: +9.8% (95% CI -4.6 to +26.2%; p = 0.187) for complex I, +8.8% (-6.4 to +26.5%; p = 0.251) for complex II, +1.7% (-11.4 to +16.7%; p = 0.808) for complex III, -0.2% (-6.9 to +7.1%; p = 0.963) for complex V and -0.9% (-10.6 to +10.0%; p = 0.868) for the phosphorylated to total PDHA1 ratio.

**Figure 8:**
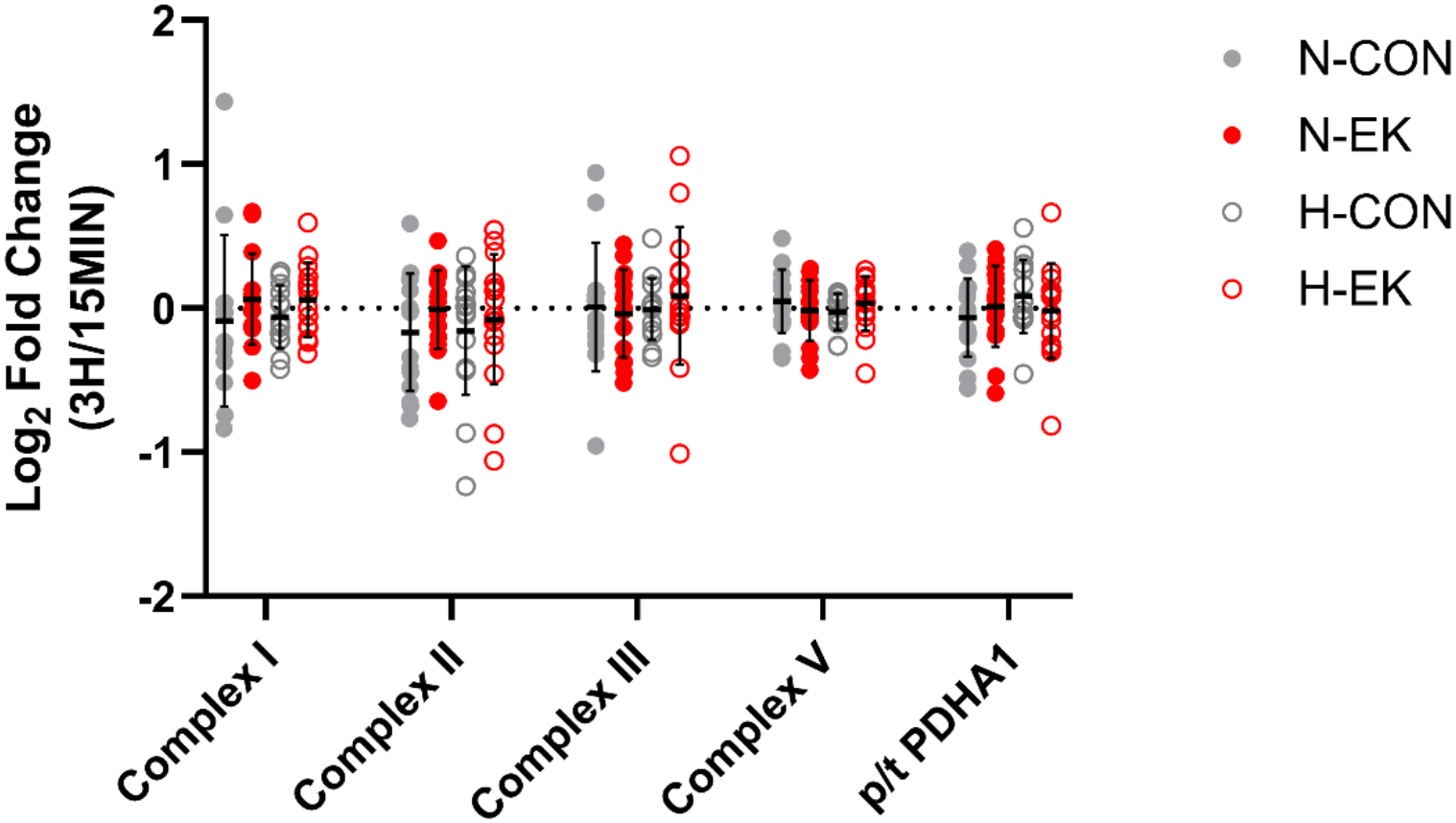
Log2 fold changes between 15MIN and 3H in protein abundance of OXPHOS complexes I, II, III, V and in the ratio of phosphorylated (Ser293) to total PDHA1, for each of the four conditions. Individual values are shown with mean and SD.

## DISCUSSION

We aimed to examine whether ketone precursor supplementation during recovery from HIIT modulates the transcriptomic response in human skeletal muscle and whether this response is influenced by hypoxia. Our findings show that EK does not elicit meaningful gene-level changes in the transcriptome, as evidenced by the low number of genes (4 out of 10,976 genes: XK, HAX1, KLHDC3 and EIF3C) that showed a different response in EK vs. CON over time. However, GSEA identified that EK induced small, coordinated changes across functionally coherent genes at the pathway level, including oxidative phosphorylation and myogenesis. Most notably, EK counteracted the post-exercise drop in oxidative phosphorylation (oxphos) related genes evident in the CON conditions. In addition, epithelial mesenchymal transition was the only pathway that showed a three-way interaction effect. This pathway showed an positive enrichment with hypoxia and negative enrichment in normoxia, while both EK conditions where stable over time.

To investigate the modulation by EK and possible further modulation by hypoxia, we first evaluated differential gene expression in the Supplement x Timepoint and Three-way (Oxygen x Supplement x Timepoint) interaction effects, respectively. The latter revealed no DEGs, and only 4 (out of 10,976 detected genes) DEGs (Eukaryotic translation initiation factor 3 subunit C (EIF3C), HCLS1-associated protein X-1 (HAX1), Kelch domain-containing 3 (KLHDC3) and X-linked Kx blood group antigen (XK)) were detected in the Supplement x Timepoint interaction. EIF3C was downregulated whereas HAX1, KLHDC3 and XK were upregulated (padj=0.04 for all). Their individual functions (translation initiation, cell survival, protein degradation and membrane function) do not suggest a coherent biological response to supplementation. As such, our findings closely align with those of Mosquera-Lopez and colleagues, showing that PEKS did not cause significant gene-level shifts in the human skeletal muscle transcriptome following exercise (17). Nevertheless, earlier work using targeted qPCR analyses revealed that PEKS influenced the transcription of specific genes (*e.g.,* VEGF, PGC-1α, AMPK) during acute post-exercise recovery (7). This contradiction likely results from the employed methodology, as genome-wide analyses may fail to detect small, yet coordinated effects due to the stringent correction required when testing thousands of genes (19).

To overcome this limitation, we employed pathway-level analyses as a comprehensive follow-up. GSEA revealed seven significantly enriched pathways for the Supplement x Timepoint interaction. Specifically, the overall gene expression of oxphos, myogenesis, adipogenesis and fatty acid metabolism pathways dropped from 15MIN to 3H in CON, whereas they remained stable in EK. For the other enriched pathways either a drop in CON and rise in EK was observed (hypoxia) or a drop in EK and rise in CON (E2F targets and G2M checkpoint).

The oxphos pathway showed the highest enrichment score. Therefore, we focused our further analyses on this pathway. A substantial portion of the leading-edge genes of adipogenesis and fatty acid metabolism (30% and 43%, respectively; data not shown) was shared with oxphos, thus likely representing a partially common signal. This observed ability of EK to positively affect oxphos gene expression is in line with previous preclinical research. Myotubes treated with βHB for 6 hours showed upregulation of oxphos related gene sets (28), while oxphos gene transcription was upregulated through βHB-induced histone modifications in C2C12 cells (29). Moreover, this pathway-level finding aligns with the previously reported targeted analysis showing an upregulation of PGC-1α in this same cohort (7). More functional measurements have also revealed that rats showed increased mitochondrial respiration with βHB (30). Finally, these findings might propose a mechanism behind the observed increase in performance after long-term βHB exposure. In mice, exercise performance increased after two weeks of caloric restriction (29), while in humans combining training with PEKS for seven weeks resulted in increased mitochondrial density, increased complex II protein content and increased exercise performance (1).

To further identify whether this signal arises from a single process in the oxidative energy production cascade or is observed throughout it, we investigated the individual processes of the oxphos pathway. This indicated that a similar temporal response as in the Hallmark oxphos pathway was evident in the pyruvate metabolism, citric acid cycle, respiratory electron transport and formation of ATP Reactome pathways. Given the minimal leading-edge gene overlap between these pathways, EK appears to affect the entire oxphos cascade rather than a single cluster of genes shared across pathways.

Whether the decease in oxphos genes in CON from 15MIN to 3H represents a decline below pre-exercise -values or a return to baseline following a transient increase cannot be determined from the present data. Moreover, existing literature does not settle the question either. Targeted analyses reported no change in individual oxphos mRNA from pre-exercise to immediately or three hours after exercise (31,32). Conversely, recent data described the trajectory as decreased after 15 minutes, unchanged after 3.5 hours and only strongly upregulated after 24 hours (33). We can therefore only conclude that EK attenuated the observed decrease in CON without respect to the pre-exercise values.

To examine whether oxphos related changes were also evident on the protein level, we measured the abundance of oxphos complexes I, II, III and V, and PDHA1 phosphorylation at Ser293. Neither showed an EK-mediated effect. For PDHA1 this may partly reflect timing, as Ser293 phosphorylation was found to return to baseline within 30 minutes following sprint-exercise (34). For the oxphos complexes, the absence of an effect was expected, as even strong induction of oxphos transcripts 24 hours after exercise does not immediately alter protein abundance (33). Whether the EK-induced transcriptional effects translate into a different mitochondrial phenotype therefore likely depends on their repetition across training sessions, as is the case for training adaptations in general (35,36). In this respect, earlier research identified increased mitochondrial density and increased complex II protein content after multiple weeks of training with PEKS (1). Therefore, our data suggest that these effect may potentially result from the repeated accumulation of the above described transcriptomic effect.

Apart from the oxphos-related pathways, the pathways myogenesis and hypoxia also decreased in CON from 15MIN to 3H but increased in EK. Rather than myogenic differentiation, the myogenesis leading-edge genes mainly contained genes of the mature contractile apparatus, calcium handling and energy buffering (*e.g.,* ACTA1, MYH7, ATP2A1, CKM) which may align with earlier observations in L6 cells that show a positive effect of βHB on mTORC1 signaling (37). Moreover, this same enhanced mTORC1 signaling has been observed after exercise with PEKS (3). The hypoxia leading-edge genes included VEGFA and PGC-1α (gene name: PPARGC1A) alongside several glycolytic genes. This is in line with the earlier qPCR analyses we performed in this cohort, in which EK increased VEGF and PGC-1α mRNA (7).

The three-way interaction revealed a single enriched gene set: Hallmark epithelial mesenchymal transition. Its leading-edge was dominated by extracellular matrix (ECM) genes, including multiple collagens (*e.g.,* COL1A1, COL3A1), collagen-modifying enzymes (*e.g.,* PLOD2, LOXL2) and fibroblast markers (*e.g.,* FAP, THY1), indicating ECM remodeling rather than a true epithelial-mesenchymal transition. In CON, this signal increased over time in hypoxia but decreased in normoxia, whereas they remained stable in both EK conditions. The hypoxia-induced increase in CON aligns with earlier *in-vitro* data showing HIF-1α dependent activation of PLOD2 and LOXL2 in human fibroblasts (38). βHB, in turn, has been shown to lower TGF-β-driven expression of ECM genes in murine adipose progenitor cells (39). This may explain the absence of an oxygen-dependent response with EK.

Apart from the effects of EK, recovery itself induced a substantial transcriptional shift, with 1937 DEGs (17.6% of all measured genes) between 15MIN and 3H. At the pathway level, TNFα signaling via NF-κβ, a gene set rich in immediate early responsive genes, decreased from 15MIN to 3H, in line with the rapid but transient induction of AP-1 related genes 15 minutes after exercise (33). Conversely, IL6-JAK-STAT3 signaling increased, consistent with SOCS3, a STAT3 target, being among the most upregulated genes 3 hours after exercise (17). The decrease in oxphos over time mainly reflects the decline in CON as discussed above.

In conclusion, EK supplementation during recovery from HIIT did not induce meaningful gene-level changes in the skeletal muscle transcriptome. However, small, coordinated shifts at the pathway level were discovered. Most notably, EK counteracted the post-exercise decline in oxphos-related gene expression observed in CON, a response that was consistent across distinct steps of the oxidative energy production cascade. Although EK did not induce alterations at the protein level, repeated attenuation of oxphos-related transcriptional declines across multiple training sessions may underlie the beneficial mitochondrial adaptations previously reported after prolonged PEKS (1).

Multiple aspects of the current study should be considered when interpreting these findings. First, as no pre-exercise biopsy was collected, we cannot determine whether the CON trajectory reflects a decline below baseline or a return towards it. Second, bulk RNA sequencing cannot resolve the cellular origin of the observed signals, which limits the cell-specific conclusions. Third, our main findings are based on pathway-level analyses. These capture coordinated shifts across gene sets but do not enable individual gene-level effects. Our findings should therefore be interpreted as a possible shift in functional pathways rather than targeted effects on specific genes. Finally, changes in transcript abundance do not necessarily translate into changes in protein content, as partly reflected by our own data. The proposed link with long-term (mitochondrial) training adaptations therefore remains to be confirmed.

## DATA AVAILABILITY

The data supporting the findings of this study are available from the corresponding author on reasonable request. Full differential expression and gene set enrichment results are provided in Supplementary Table S1.

## AUTHOR CONTRIBUTIONS

Conceptions and design: WL, MS, CP. Data collection: WL, MS, NV, SV. Data interpretation, manuscript drafting and editing: WL, KK, CP.

---

**Supplementary Table S2.** Western blot data analyses showing the effects of PEKS and hypoxia on skeletal muscle OXPHOS and PDHA1 phosphorylation during recovery (3H vs. 15MIN). Estimates and confidence intervals are geometric means, obtained by back-transforming log2 differences. Terms were tested using a mixed effects model (REML) on 3H minus 15MIN log2 differences. Positive signs indicate a larger increase in EK, hypoxia, or a larger EK effect in hypoxia for the Supplement x Time, Oxygen x Time and Three-way interaction, respectively. Outliers (4 data points) were excluded, yielding 55 (complex I), 58 (complex III and V), and 59 (complex II and p/t PDHA1) of 60 possible observations.

| **Outcome** | **Effect** | **Estimate (%)** | **95% CI (%)** | **p-value** |
|---|---|---|---|---|
| Complex I | Supplement x Time | +9.8 | -4.6 to +26.2 | 0.187 |
|  | Oxygen x Time | +0.8 | -12.4 to +15.9 | 0.915 |
|  | Three-way | -2.1 | -26.0 to +29.5 | 0.879 |
| Complex II | Supplement x Time | +8.8 | -6.4 to +26.5 | 0.251 |
|  | Oxygen x Time | -2.1 | -16.5 to +14.8 | 0.778 |
|  | Three-way | -5.0 | -29.9 to +28.7 | 0.720 |
| Complex III | Supplement x Time | +1.7 | -11.4 to +16.7 | 0.808 |
|  | Oxygen x Time | +3.8 | -9.6 to +19.2 | 0.588 |
|  | Three-way | +10.1 | -16.5 to +45.0 | 0.489 |
| Complex V | Supplement x Time | -0.2 | -6.9 to +7.1 | 0.963 |
|  | Oxygen x Time | -0.8 | -7.5 to +6.4 | 0.821 |
|  | Three-way | +8.7 | -5.5 to +25.1 | 0.237 |
| p/t PDHA1 | Supplement x Time | -0.9 | -10.6 to +10.0 | 0.868 |
|  | Oxygen x Time | +4.2 | -6.1 to +15.5 | 0.433 |
|  | Three-way | -11.8 | -28.3 to +8.5 | 0.230 |

